# High and variable costs of immunity against plasmids drive a sparse distribution of defence systems in bacteria

**DOI:** 10.64898/2026.12.03.770804

**Authors:** Anja Nenninger, Ekaterine Kikodze, Paul Johnston, Andrew Matthews, Nivethanaa Pulavan, Sonja Lehtinen, Tatiana Dimitriu

**Affiliations:** Biomedical Sciences Research Complex, School of Biology, University of St Andrews, St Andrews KY16 9ST, UK; Department of Computational Biology, University of Lausanne, Lausanne, Switzerland

## Abstract

Defence systems in bacteria are both diverse and sparsely distributed. The pan-immunity model proposes this distribution derives from costs associated with defence system carriage, combined with transient benefits and horizontal transmission. However, uncertainty both about the molecular basis for carriage costs and the context in which such costs are relevant, limits robust eco-evolutionary predictions of pan-immunity. Here we show that defending against conjugative plasmids can be lethal. In *Escherichia coli*, carriage of restriction-modification systems prevented plasmids from establishing entry exclusion, leaving cells exposed to lethal zygosis - death caused by unregulated conjugative mating. Lethal zygosis occurred across plasmid families and all major restriction-modification types, promoted by both efficient plasmid transfer and efficient restriction. Further, competitive dynamics in freely encountered coexistent natural isolates was mediated by a native defence system causing lethal zygosis. Costs varied drastically between plasmid-defence combinations, and were comparable in magnitude to the opportunity cost of blocking beneficial plasmids. A model incorporating these high, environment-dependent costs reproduced the rarity and coexistence patterns of defence systems observed in genomic data. Defence against plasmids thus emerges as a major, overlooked force shaping the distribution of bacterial immunity.

## Introduction

Bacteria exhibit extensive diversity in their encoded defence mechanisms against mobile genetic elements (MGEs). A given genome commonly encodes several defences, but a given defence is present only in a minority of genomes (1). To explain these patterns, the pan-immunity model proposes that population-wide diversity is maintained through a cycle of a) selection of defences by phage predation, b) loss of defences due to cost of carriage and c) re-acquisition by horizontal gene transfer (HGT) (2). The role of HGT in maintenance of defence diversity and the benefits of defences in providing resistance to phages have been explored in detail (3,4). In contrast, the existence of, and reasons for large costs of defence carriage have received less attention. Comparative genomics shows that defence gene carriage is dynamic with frequent HGT and loss, and that defence systems are one of the functional classes with highest cost at evolutionary timescales, second only to MGEs (5,6). Yet, the proximal causes for this cost are not obvious (7). Defences can entail a metabolic cost (8,9) and their activity can be deleterious, for instance due to auto-immunity (10–13), but it remains unclear if these costs would be higher than ones conferred by the activity of any other gene classes.

Here, we explore the possibility that a major cost of defences arises from their action against conjugative plasmids. Some recently discovered defence systems specifically recognize plasmids (14–16). More widespread systems targeting specific DNA motifs, including restriction-modification (RM) and CRISPR-Cas systems (respectively the most and second most prevalent systems in prokaryotes (1)), recognize plasmids that contain their target sequences. Accordingly, plasmids are largely restricted by RM systems, although they encode various functions limiting the impact of restriction (17). Defending against plasmids could be harmful in at least two ways: first by preventing the uptake of beneficial genes leading to opportunity costs (18–20), as plasmids commonly encode genes beneficial to their host (21). Secondly, defences can trigger lethal zygosis (22), a phenomenon whereby recipient cells die when exposed to excess plasmid donors (23,24), caused by the direct effects of conjugative pili or by membrane and replication stress due to an excess of ssDNA (25,26). Striking examples of lethal zygosis occur in systems where plasmids do not establish successfully in recipients: either with Hfr cells in which integrated plasmids transfer chromosomal DNA, or with plasmids expressing conjugative pili but defective in conjugation (27). Most conjugative plasmids encode entry exclusion functions, which prevent transfer of the same plasmid from neighbouring donors (28). Entry exclusion in new transconjugants abolishes lethal zygosis (25,26,29), explaining why it is not observed with most conjugative plasmids in permissive strains. Recently, a study showed that carriage of either EcoRII RM or engineered CRISPR-Cas9 lead to lethal zygosis in the presence of conjugative plasmid RP4 (22). Here, we hypothesised that variation in defence efficiency and in plasmid fitness effects across environments leads to large but variable costs of defence carriage, and is a significant factor in the sparse distribution of defence systems observed in nature. First we focus on RM systems, as the most prevalent type of defence system, and show their cost relies on both plasmid transfer efficiency and defence efficiency. We then show that lethal zygosis also occurs in natural isolates of *E. coli*, establishing a direct link between defence carriage, plasmid-induced lethality and competitive dynamics of naturally co-existing strains. Finally, we compare the cost of lethal zygosis to the opportunity cost experienced when plasmids provide benefits to their host and describe how taking both costs into account can contribute to explain patterns of defence system distribution in bacteria.

## Results

### EcoRV carriage kills cells defending against plasmid transfer

We first tested the well-characterised conjugative plasmid RP4, and RM system EcoRV. Lethal zygosis was previously characterised with defective RP4 variants (25); and EcoRV restricts a range of plasmids including RP4 (17). We ran competition experiments between a reference recipient (R_ref_, without defence), expressing a red fluorescent protein, and a test recipient (R_test_) carrying either no defence (control) or EcoRV on a plasmid (Fig. 1A). The two competitors were mixed with a donor carrying RP4 (or a control carrying no conjugative plasmid), and incubated for 3h on agar to allow efficient conjugation (30). In the absence of RP4, carriage of the EcoRV-containing plasmid imposed a cost on its host (Fig. 1B, change in proportion −0.18 ± 0.04, *p* = 4.9 10^−5^). Strikingly, RP4 presence caused a large decrease in EcoRV strain proportion, with near extinction in some replicates (estimate −0.54 ± 0.04, *p* = 2.2 10^−14^). We observed the same dynamics using confocal microscopy (Fig. S1). Propidium iodide (PI) staining indicated an elevated number of membrane-permeabilised cells specifically for EcoRV strain in the presence of RP4 (Fig. 1C and S2A). Adding EcoRV RM (that contains both EcoRV endonuclease and methylase) to RP4 donor strain abolished RP4 restriction and abolished the decrease in EcoRV proportion observed with the unmethylated donor (Fig. S2, EcoRV change in proportion, unmethylated RP4 vs no plasmid, −0.39 ± 0.04, *p* = 1.8 10^−10^; methylated RP4 vs no plasmid, no effect, *p*=0.97). Thus, EcoRV recipients experience lethal zygosis specifically triggered by restriction of RP4. EcoRV-carrying cells also decreased in absolute numbers compared to all other treatments (Fig. S2D, 14 ± 1.38 fold decrease in cell density vs R_ref_, *p* = 3.7 10^−9^), consistent with death due to plasmid restriction.

**Figure 1:**
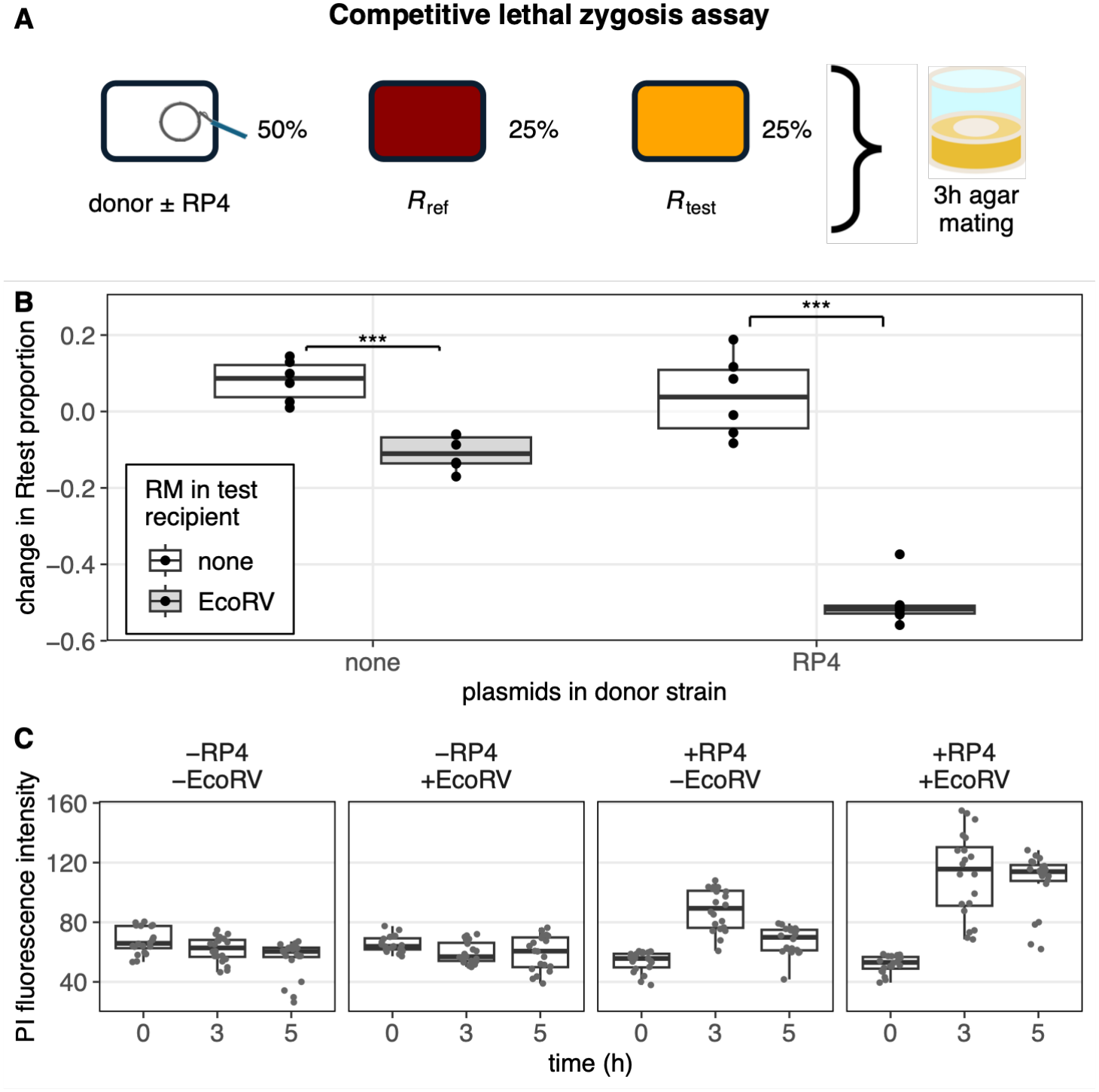
EcoRV carriage leads to death in the presence of conjugative plasmid RP4 by preventing plasmid establishment. A: experimental design of competitive lethal zygosis experiments. The change of proportion of R_test_ recipients against R_ref_ recipients, R_test_ / (R_test_+R_ref_) is shown in B, in the presence of a donor containing no plasmid or RP4. The centre value of the boxplots shows the median, boxes the first and third quartile, and whiskers represent 1.5 times the interquartile range. Individual replicates are shown as dots (n=6). C shows quantification of PI fluorescence intensity after exposing individual recipient strains (± EcoRV) to donors ± RP4 for 3h and 5h.

Based on previous work on RP4-derived systems, we expected any killing to depend on pili production, and any RM-specific effect to depend on DNA transfer. Indeed, RP4 effect on EcoRV-carrying cells was abolished in a *trbC* mutant (producing no pili), which did not affect any recipient, and in an *oriT* mutant (which does not transfer itself), which killed both permissive and restrictive recipients equally (Fig, S3). We also expected entry exclusion mutants to trigger lethal zygosis independently of RM carriage (26). A *trbK* mutant did not lead to lethal zygosis because its transfer rate was also reduced (Fig. S3), but RP4 presence *in trans* did protect EcoRV carriers from lethal zygosis (Fig. S4), consistent with the expected role of entry exclusion. Finally, we expect lethal zygosis to only happen at high donor:recipient ratios (22,23,25). Indeed, lethal zygosis was frequency-dependent and was strongly reduced when plasmid donors represented less than 20% of the initial population (Fig. S5). This threshold is lower than observed previously (22,25), likely because here R_ref_ cells receive the plasmid efficiently and rapidly act as secondary donors.

### Lethal zygosis is triggered by diverse plasmids and requires high transfer and restriction efficiencies

We next asked whether lethal zygosis could be triggered by other plasmids. We chose plasmids representative of families spreading antimicrobial resistance (AMR) within Enterobacteriaceae, with relatively high transfer rates on agar (30), and varying in their replication, transfer and accessory genes. As above, we competed our test recipient against a reference recipient, allowing us to quantify plasmid transfer efficiency in the absence of RM, and RM efficiency. We used two mating conditions: mixing overnight cultures directly, or concentrating cultures 10-fold to maximise the possibility of contact between donors and recipients. We found a significant decrease in proportion of cells carrying EcoRV in the presence of some but not all plasmids (Fig. 2A). This effect was significant across both mating conditions for RP4, pB10, RIP113 and pOX38, and with concentrated inocula for pCU1 and pRK100.

**Figure 2:**
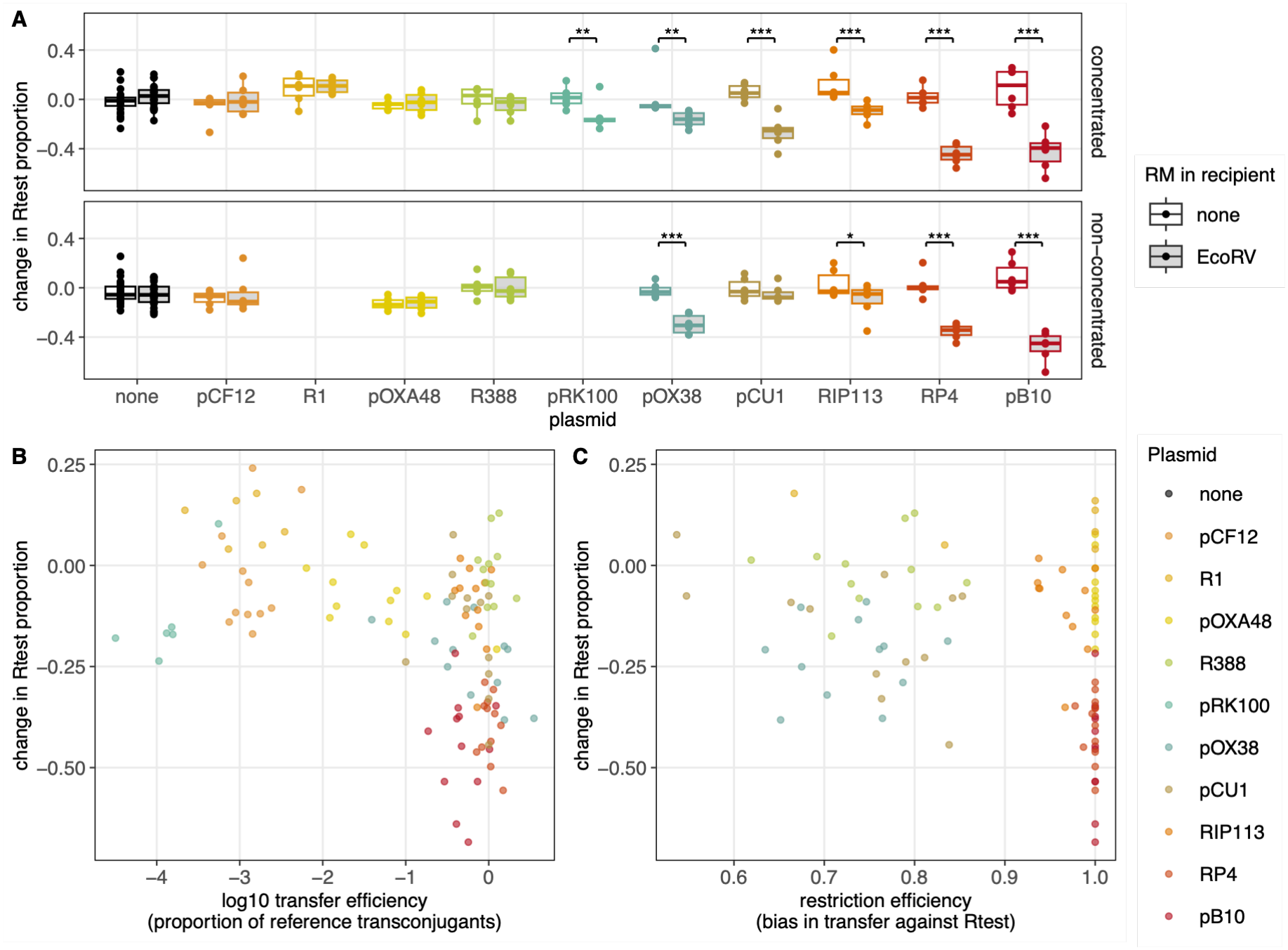
Defence-associated death happens across plasmid types but requires high transfer and defence efficiency. A shows the change in proportion of test recipients against standard recipients depending on plasmid donor, and with or without concentration of inocula. The centre value of the boxplots shows the median, boxes the first and third quartile, and whiskers represent 1.5 times the interquartile range. Individual replicates are shown as dots (n=6). Asterisks indicate plasmids for which RM carriage has a significant effect on proportion change, corresponding to the effect of lethal zygosis (*, 0.01 < *p* < 0.05; **, 0.001 < *p* < 0.01; *** *p* < 0.0001). In B and C, the change in proportion of EcoRV-carrying recipient is shown for individual replicates as a function of transfer efficiency (quantified as T_ref_ / R_ref_ with T transconjugant density and R recipient density, B) and of defence efficiency (quantified as T_ref_/(T_test_+T_ref_), C).

As plasmids vary in their transfer efficiency as well as in their sensitivity to restriction, we next tested if these traits correlated with the extent of lethal zygosis. First, to evaluate transfer efficiency independently of defence, we measured the proportion of R_ref_ (without any defence) which received plasmids. This proportion spanned four orders of magnitude across plasmids (Fig. 2B). We found a significant, negative correlation between transfer efficiency and the decline in the proportion of the EcoRV-carrying strain proportion (Fig. 2B, change in R_test_ ∼ log_10_(transfer efficiency), transfer efficiency effect F_1.106_ = 22.6, *p* = 6.3 10^−6^, estimate −0.061 ± 0.013). This indicates that only plasmids with high transfer efficiencies can cause lethal zygosis, whereas plasmids transferring at lower rates likely fail to inflict sufficient damage to cause a measurable effect. To test for the effect of transfer efficiency without changing the plasmid, we used the fact that RP4 transfers much less efficiently in liquid (30). Indeed, in liquid cultures RP4 did not cause a decline in EcoRV carriers (Fig. S6), confirming that high transfer efficiencies are required for lethal zygosis. Secondly, to evaluate plasmid sensitivity to restriction, we measured the proportion of transconjugants present within R_ref_: in the absence of restriction, we expect a proportion of 0.5 (equal transfer to R_ref_ and R_test_), and perfect restriction would lead to a proportion of 1 (no plasmids in R_test_). We observed a strong correlation between restriction efficiency and changes in EcoRV-carrying strain proportion (Fig. 2C, change in R_t_ ∼ T_ref_ / (T_ref_+T_test_), F_1.88_=8.0, *p* = 0.0058, estimate −0.42 ± 0.15). Thus, lethal zygosis requires high efficiency of restriction. This requirement for efficient restriction is further confirmed by the absence of lethal zygosis when RP4 is protected by methylation (Fig. S2).

Collectively, these results demonstrate that lethal zygosis requires plasmids with high transfer rate, and defences with high efficiency against conjugation. Interestingly, plasmid identity still has a large, statistically significant effect even after accounting for these (change in R_test_ proportion ∼ log_10_(transfer efficiency) + restriction efficiency + plasmid, transfer efficiency effect F_1,75_ = 20.9, *p*=1.9 10^−5^, restriction effect F_1,75_ = 52.9, *p* = 2.8 10^−10^, plasmid effect F_6,75_ = 21.1, *p* = 2.3 10^−14^), suggesting that other plasmid characteristics impact the intensity of lethal zygosis.

### Diverse RM systems cause lethal zygosis in a plasmid-specific manner

We next asked if our results generalise to RM systems of different types and specificities. We previously showed that restriction efficiency varies largely across plasmid-RM combinations (17). We hypothesised that in turn, lethal zygosis would vary strongly depending on the specific plasmid-RM pair. Here, we estimated lethal zygosis by measuring the cell density of RM-carrying strains after 3h mating (without a standard competitor). To limit the confounding effect of plasmid transfer efficiency, we focused on plasmids with relatively high transfer efficiencies.

We quantified the effect of each plasmid on recipient fitness as the recipient’s relative density in presence of a plasmid donor compared with a plasmid-free donor (Fig. 3). Recipient fitness was significantly influenced by plasmid identity, recipient genotype, and their interaction (relative density ∼ plasmid × recipient, plasmid effect F_5,154=_41.8, *p* < 2.10^−16^, recipient effect F_5,154 =_ 18.3, *p* = 3.10^−14^, interaction effect F_5,154=_6.4, *p* = 8.10^−14^). Notably, plasmid-carrying donors also reduced the fitness of recipients lacking defence systems (“none” treatment, Fig. 3), suggesting that plasmid carriage and/or plasmid acquisition imposes a substantial fitness cost. For a given RM strain, none of the plasmids caused increased cell densities; on the other hand, several plasmid-RM pairs had significant decreases in recipient densities (Fig. 3). For instance, pB10 led to a strong decline in recipient density for most RM systems, except EcoBI. EcoRV carriage was associated with some of the highest costs but not for all plasmids; and the EcoBI-carrying strain was not much affected by most plasmids, with the exception of pOX38, for which it was the most affected strain. Thus, lethal zygosis is strongly dependent on plasmid-defence pairs. In some cases, this can be directly related to the number of restriction sites on plasmids: for instance, EcoRV restricts efficiently both RP4 and pB10, whereas EcoRI restricts efficiently only pB10, as RP4 contains only 1 EcoRI site and pB10 contains 8 (17). Accordingly, both plasmids cause lethal zygosis for EcoRV-carrying cells, but only pB10 for EcoRI. Thus, plasmid variable sensitivity to different RM systems translates into variable lethal zygosis for different RM systems.

**Figure 3:**
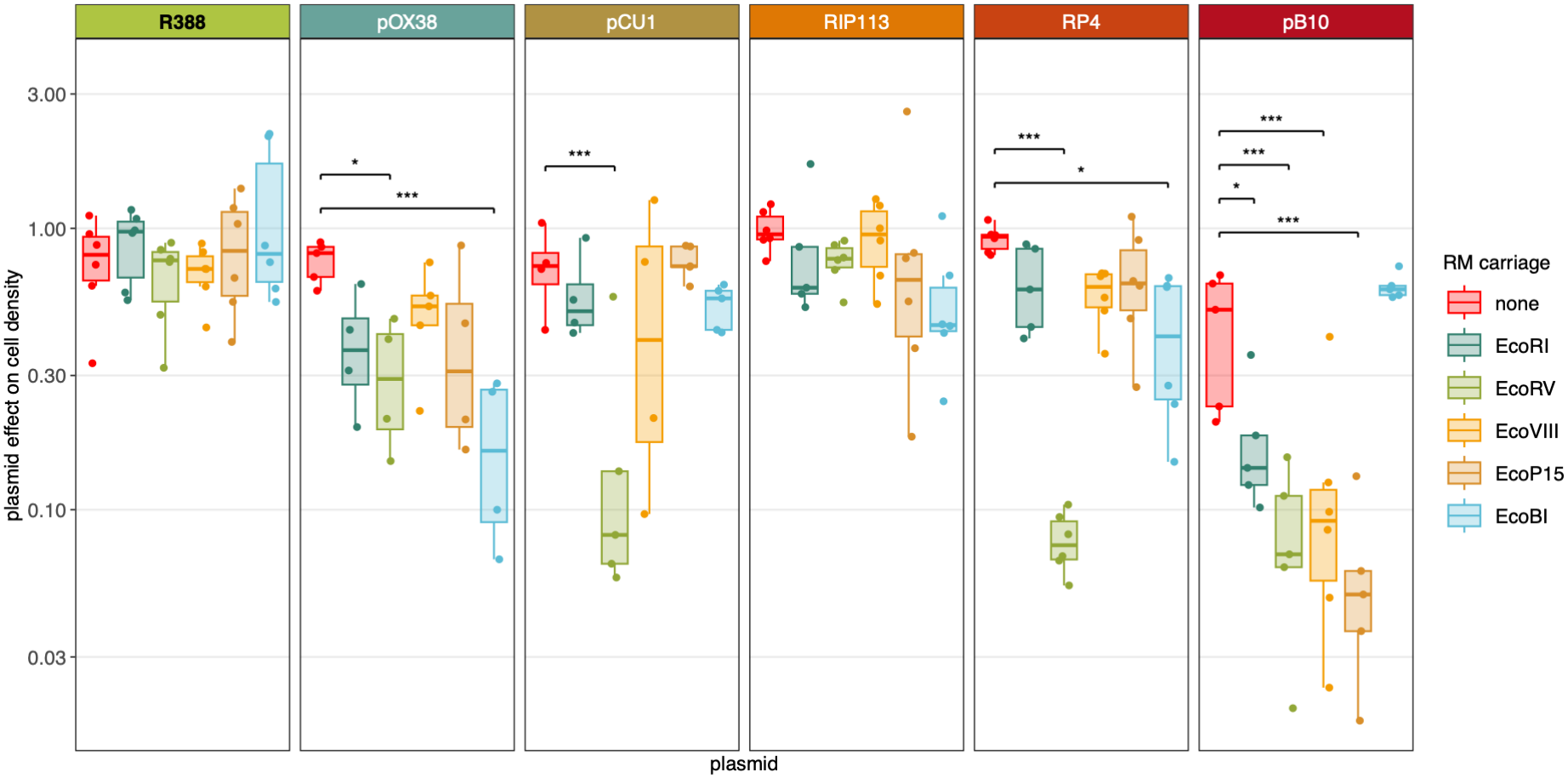
Defence-associated lethal zygosis depends on specific RM-plasmid pairs but affects all types of RM systems. The effect of conjugative plasmid presence on the density of recipient strains carrying no defence (“none”) or different RM systems is shown after 3h competition, calculated as the relative density of recipients in the presence of each conjugative plasmid compared to a no plasmid donor. The centre value of the boxplots shows the median, boxes the first and third quartile, and whiskers represent 1.5 times the interquartile range. Individual replicates are shown as dots (n=6). Asterisks indicate plasmids for which RM carriage has a significant effect on cell density (Dunnett tests on log_10_(plasmid effect) against the no RM control, *, 0.01 < *p* < 0.05; **, 0.001 < *p* < 0.01; *** *p* < 0.0001).

### Lethal zygosis affects co-existent natural isolates

Up to this point, we have studied isolated RM systems cloned into laboratory strains (31). Next, we explored whether barriers to conjugation present in natural isolates also cause lethal zygosis. We used a collection of *E. coli* isolates from populations of cattle (32), in which we previously observed large variation in plasmid recipient ability (33). Here, for three different plasmids, conjugation efficiency spanned 6 orders of magnitude across 11 isolates (Fig. S7). In all cases, the laboratory strain MG1655 had the highest conjugation efficiency, suggesting most natural isolates contain defences limiting conjugation. Next, we used two isolates, R1.9 and R3.1 isolated from the same field (32), and thus coexistent competitors, to test for lethal zygosis in direct competition (Fig. 4A). We marked both isolates with reciprocal fluorescence markers, and focused on RP4 plasmid, as R1.9 strongly restricts RP4 whereas R3.1 does not (Fig. S7, 10^6^-fold difference in transfer efficiency). We found that R1.9 decreased strongly in proportion against R3.1 specifically when the donor carried RP4 (Fig. 4B; RP4 effect −0.24 ± 0.04 when gfp-marked, F_1.10 =_ 30.3, *p* = 0.00026; −0.30 ± 0.06 when rfp-marked, F_1.10_ = 23.9, *p* = 0.0006). Confocal microscopy confirmed the dynamics observed with colony counts and additionally showed striking spatial structuring, with zones of relative protection of the restricting strain, and others where the restricting strain appears largely absent (Fig. 4C). This pattern was not observed in competitions between laboratory strains (see Fig. S1), consistent with natural isolates being more prone to biofilm formation leading to variation in cell-to-cell contact with the donor. PI staining showed similar patterns, with localised zones of intense killing specifically for the restricting strain R1.9 in presence of RP4 (Fig. S8)

**Figure 4:**
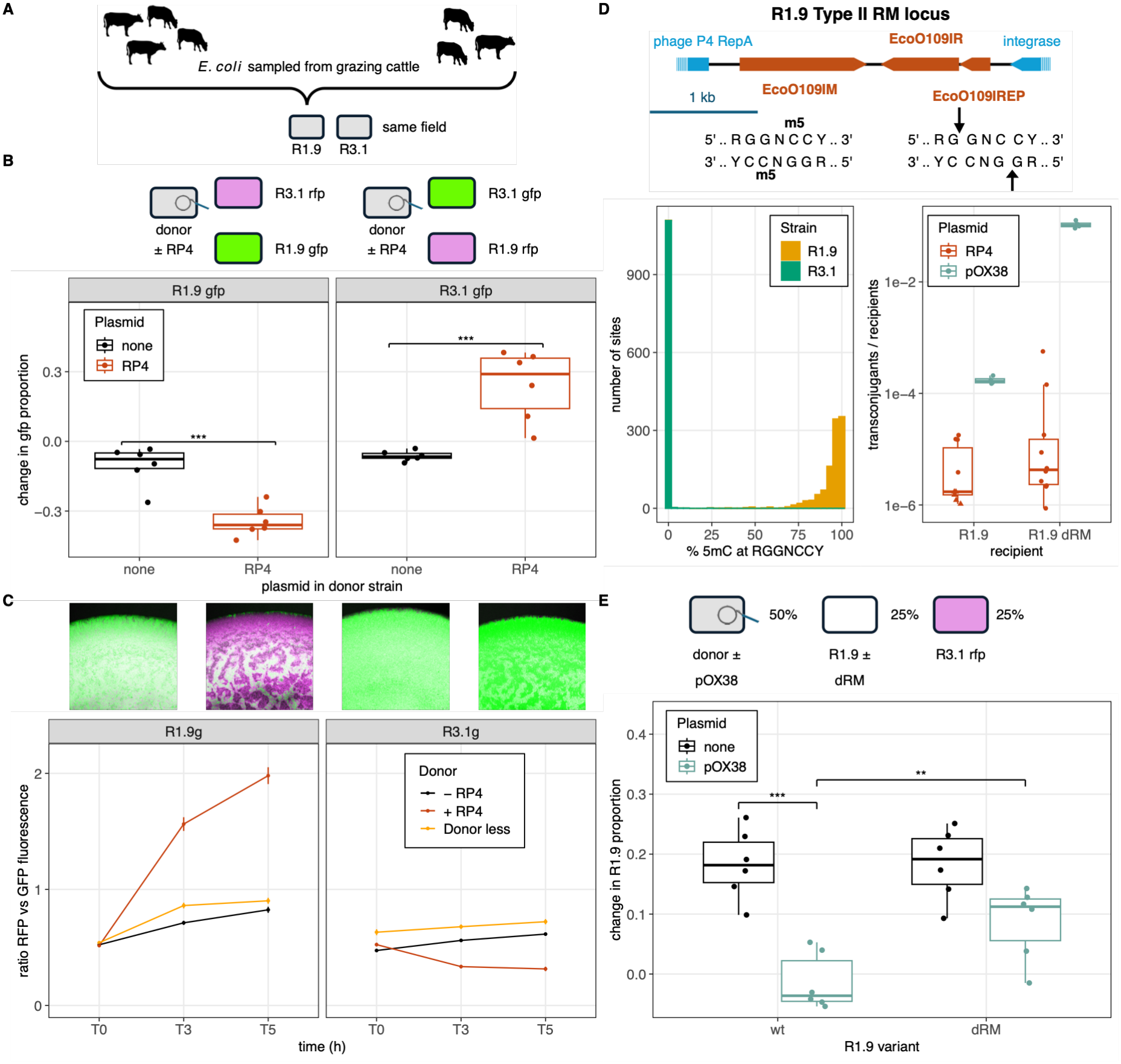
Lethal zygosis leads to competitive exclusion of natural isolates carrying RM. A: natural isolates studied. R1.9 and R3.1 were isolated from the same population. B shows the change in proportion of the gfp-marked isolate against the rfp-marked isolate, depending on exposure to a donor with or without RP4. C shows corresponding confocal microscopy imaging. GFP is shown in green and RFP in magenta. Graphs below show the ratio of RFP against GFP fluorescence quantified over time. D: R1.9 Type II RM locus, methylation at its recognition site and activity against plasmids. The left graph shows the number of sites within each genome as a histogram, function of the percent methylation of sequenced reads. The right graph shows the effect of EcoO109I RM knockout on transfer efficiency for RP4 and pOX38, measured as the ratio of transconjugants per recipient. E shows the change in proportion of the unmarked R1.9 isolate against the rfp-marked R3.1 isolate, depending on pOX38 presence in the donor and R1.9 locus inactivation. In B, D and E, the centre value of the boxplots shows the median, boxes the first and third quartile, and whiskers represent 1.5 times the interquartile range. Individual replicates are shown as dots.

Aiming to identify the genetic basis for R1.9 low recipient ability, we sequenced both isolates. R1.9 and R3.1 both contained a diversity of putative defence systems (Table S5), many with no known activity against plasmids (34,35). R1.9’s chromosome contains a Type II RM system, annotated as EcoO109I (36), located in a previously identified defence hotspot of *E. coli* (hotspot #37, (37)) and associated to a P4 prophage defence hotspot (37,38) (Fig. 4D). The R3.1 genome contains a Type I RM system in the same hotspot (Fig. S9). Nanopore methylation patterns were consistent with these being the only active RM systems in each strain: methylation analysis identified 3 methylated motifs in both strains, two shared motifs corresponding to dam and dcm methylation (both conserved across *E. coli* genomes), the predicted EcoO109I recognition site RGGNCCY (36) for R1.9 and a Type I methylation site, CAGNNNNNGTC for R3.1. Across the 554 occurrences of the RGGNCCY recognition site in the R1.9 genome, a mean of 93.6% of reads were methylated per position with only 9 positions below 50% methylation. In contrast, R3.1 and MG1655 averaged 0.05% methylation, with no position above 25%. (Fig. 4D). To test EcoO109I involvement in plasmid restriction and lethal zygosis, we generated R1.9dRM, a knockout mutant in which EcoO109I RM is inactivated. Transfer to R1.9dRM was not increased for RP4, suggesting other genes are involved (Fig. 4D right). However, transfer of pOX38 plasmid was strongly increased. Thus, we next performed lethal zygosis assays using pOX38. Indeed, pOX38 carriage in donor cells led to a decline in R1.9 proportion (pOX38 effect −0.20 ± 0.03, *F*₁,₂₀ = 35.9, *p* = 7 × 10⁻⁶), which was partially relieved in R1.9 dRM (+0.10 ± 0.03 vs wt under pOX38, *F*₁,₂₀ = 9.3, *p* = 0.006). Thus, carriage of native RM EcoO109I is directly responsible for a competitive cost borne by R1.9 against co-existing R3.1 due to its involvement in lethal zygosis.

### Lethal zygosis and opportunity costs act in different environmental contexts

We next contrasted costs arising from lethal zygosis with the other cost from defence against plasmids: the opportunity cost of preventing acquisition of beneficial genes (here AMR genes). To evaluate this, we first measured the proportion of restricting strains in transconjugant populations at the end of lethal zygosis assays (Fig. S10A), equivalent to sudden antibiotic exposure that killed all cells apart from transconjugants. Several plasmids that did not induce lethal zygosis due to low transfer rate did lead to large opportunity costs in several restricting strains, consistent with the opportunity cost being determined directly by restriction efficiency. However, the opportunity cost also depends on the timing of antibiotic exposure vs defence efficiency: when applying antibiotics after 24h mating, R1 plasmid (which escapes restriction in a few hours despite initial susceptibility) does not cause any detectable cost, whereas pRK100 plasmid (which does not escape restriction over the 24h) still imposes strong opportunity costs for all RM systems tested (Fig. S10B). Thus, opportunity costs are less dependent on plasmid characteristics but require environments in which plasmids are beneficial.

### High but variable defence costs promote heterogeneity in defence systems across genomes

Collectively, our experiments show that conjugative plasmids impose high but variable costs on defence system carriage. We hypothesise that such cost distribution could help explain why defence systems are generally rare in bacterial populations, despite often conferring large benefits when allowing survival against phages. To understand how the variability in the costs of defence systems affects their prevalence and diversity, we built a metacommunity model of bacterial strains that either carry or lack each of three defence systems (Fig. 5A). Strains occupy eight interconnected communities linked by migration and are exposed to three phages (present in all communities), each countered by one defence system. Carrying a defence system imposes a fitness cost, which varies between communities, reflecting e.g. variability in which plasmid donors are present in each community. We simulated the model to equilibrium for many configurations of costs across communities and asked how the number of coexisting genotypes depends on how variable those costs are between communities (see SI Text for more detailed result description and Fig. S11 for an alternative cost parametrisation). We found that the proportion of genotypes carrying a given defence system declined with its average cost across communities (Fig. 5B), indicating that more costly defence systems are lost. At the level of whole communities, however, cost heterogeneity promoted diversity: the number of genotypes present at equilibrium increased with the variability of defence costs among communities (Fig. 5C), with the configurations showing the largest variation in cost between communities sustaining the most genotypes. Thus, high but variable costs across communities allow coexistence of more defence system genotypes at the community level, despite each of them being present in lower proportion.

**Figure 5.**
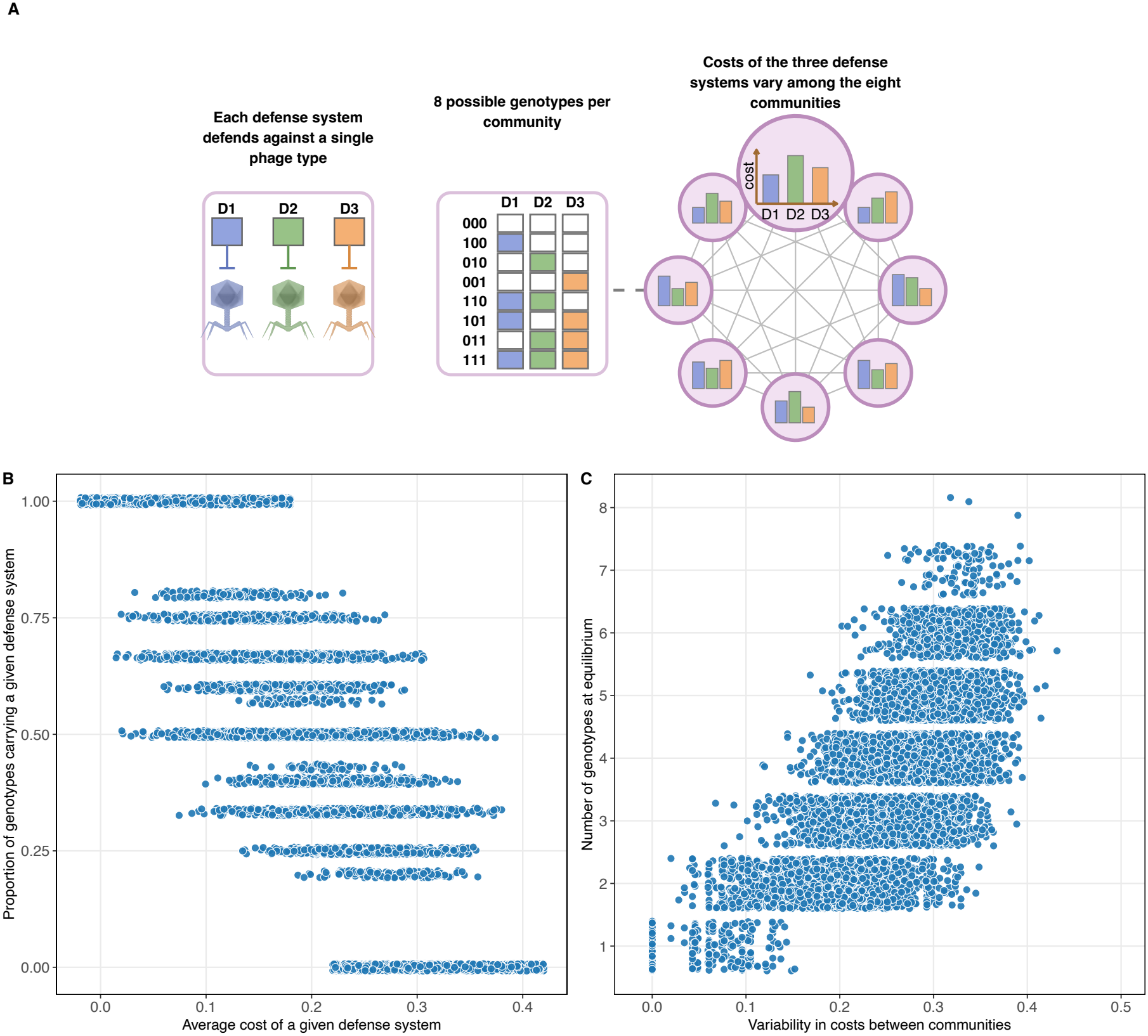
Costly defence systems are lost, variability in defence costs across communities sustains genotypic diversity. (A) Schematic of the model. Each community carries a distinct cost for a given defence system (bars), and each genotype is defined by the presence or absence of each of three defence systems. Each defence system confers protection against a specific phage. (B) The proportion of genotypes carrying a defence system decreases with its average cost across communities. (C) Greater variability in defence costs between communities supports more coexisting genotypes across communities. In B and C, each point represents one simulated configuration (n = 10,000), in B the x-axis shows the average cost, in C the x-axis measures the variability in defence costs between communities (mean pairwise Euclidean distance between the eight communities’ cost profiles). The y-axis shows the number of genotypes coexisting at equilibrium. Points are jittered vertically and drawn with transparency, so darker regions indicate a higher concentration of configurations.

## Discussion

Here, we show that carriage of defence systems leads to fitness costs when acting against conjugative plasmids with sufficiently high transfer rates. The fitness cost we uncover is extremely high, with death of most defence carriers in many cases. This is significantly higher than previous experimental estimates for either CRISPR-Cas (9) or RM (12). In the case of RM, only low costs have been identified, and only in very low resource environments or using mutants impaired in homologous recombination, which increases auto-immunity effects (12). Abortive infection might lead to large costs if activated in the absence of phage infection, but that is unlikely to happen simultaneously in most cells of the population. The cost of expression of several defences was shown to trade-off with their benefits against phages (13), yet this was visible only using overexpression systems, again suggesting that native costs are low. In contrast, lethal zygosis happens here with native defences. Combined with opportunity costs of defence against plasmids, lethal zygosis will provide a strong selective pressure for loss or inactivation of defences (19). Genomic evidence indeed shows that defence systems are commonly lost (5,6) and that RM systems are frequently inactivated (39).

Both types of costs should be extremely variable across environments: lethal zygosis depends on exposure to plasmids which are sensitive to a given defence system, which varies largely among plasmid-defence pairs; and in conditions favouring efficient transfer, which can require specific environments (e.g. many plasmids do not transfer well in liquid). Plasmids carry accessory genes whose benefits are strongly environment-dependent, making opportunity costs similarly variable. Opportunity costs also depend on plasmids providing benefits in the window of time when defences are effective, which can be short for RM. In our mathematical model, considering both the intensity and variation in costs from our experimental data lowers the prevalence of individual defences and increases the number of defence genotypes that co-exist in populations Equally, defence against phages can be maintained by negative frequency-dependent selection, due to the success of phages specialising on abundant genotypes (40,41). In the case of RM systems, due to the epigenetic nature of methylation, phages only evade the host they have infected last, which further promotes population-wide diversity in RM (42,43). Still, high costs of carriage are needed to explain the rarity of individual systems (42). Overall, including costs associated to plasmid defence in our model leads to patterns of defence system distribution consistent with these observed in genomic data.

Lethal zygosis was first observed in laboratory Hfr strains or engineered systems, and its relevance in natural systems was overlooked. Here, we show that several RM systems across RM types (I, II and III) cause lethal zygosis in the presence of various plasmids, depending primarily on defence efficiency. Others have shown a similar effect with engineered CRISPR-Cas9 (22), suggesting that any intracellular defence preventing establishment would have the same effect. RM and to a lower extent CRISPR-Cas are the most abundant defences against both phages and plasmids, thus our results have implications for a large proportion of defence systems present across bacteria. Importantly, we demonstrate such costs not only using independent, controlled systems, but also due to native systems in a natural isolate against a coexisting competitor. Lethal zygosis is likely to be less directly relevant for cell surface components that hinder mating itself, like capsules (44), as they might protect from mating-associated damage, or for defences acting via abortive infection (14,45), as these already function by causing death or inhibiting growth. Here, death might be an evolved defence adaptation in cases where abortive infection has evolved specifically against costly plasmids, or more akin to auto-immunity costs for defences evolved to function against phages (46).

From the plasmid perspective, lethal zygosis kills non-permissive hosts but does not directly give plasmids access to new hosts. Benefits to plasmids are likely to require strong local competition between plasmid hosts and non-permissive cells. Moreover, plasmids already experience direct selection to increase their transfer rate and evade defences (47–49). Thus, lethal zygosis is unlikely to be the primary driver shaping evolution of plasmid transfer rates but might be better considered a minor side effect of selfish spread for plasmids, and a major trade-off of defence against phages for recipient bacteria. Still, we observe variation in plasmid ability to cause damage, even after accounting for variation in transfer and defence efficiency. This could arise from variation in the dynamics of anti-defences and entry exclusion gene expression once plasmids enter the recipient cell (50,51), which would impact both plasmid success and damage to the cell in cases where plasmids ultimately fail to establish. Lethal zygosis might instead shape selective pressures acting on the donor, which could harm its competitors when expressing plasmid conjugative machinery at higher levels, via “spiteful transfer” (52,53). RM defence would be especially relevant here, as killing would occur only when donors and recipients do not share the same RM systems, protecting kin from harm (33,52). Finally, lethal zygosis will have indirect consequences on the interactions between bacteria and the other MGEs that defences protect against. In the context of phage therapy, selecting against defences that act against both plasmids and phages might ultimately help the efficacy of treatment.

## Materials and methods

### Strains, plasmids and growth conditions

Strains of *E. coli* used in all experiments are listed in Table S1. All conjugation and competition experiments used the 2,6 diaminopimelic acid (DAP) auxotrophic strain MG1655Δ*dapA*::ErmR as donor, containing either none or one conjugative plasmid, and in some cases accessory plasmids. Conjugative plasmids are listed in Table S2 with the antibiotics used to select for carriage. Recipient strains were either the standard competitor MG1655 attTn7::RFP (R_ref_), MG1655Δ*lacZ*, MG1655Δ*lacZ* carrying RM systems on plasmids or WA251 carrying EcoBI on the chromosome (described in (31)), or natural isolates from (32) marked with rifampicin resistance as described in (33), with or without low-copy plasmids expressing fluorescent protein markers, N-GFP or N-RFP. Table S3 details competitors used for each competition experiment.

Liquid overnight cultures were grown shaking (150rpm) in LB (Miller’s LB Broth Base, Invitrogen #11558866) growth medium. For solid medium 1.5% agar (Fisher #10548030) was added. Antibiotics were added at the following concentrations: ampicillin (100 μg/mL), chloramphenicol (20 μg/mL), erythromycin (250 µg/mL), kanamycin (50 μg/mL), streptomycin (50 μg/mL), tetracycline (10 μg/mL), and trimethoprim (25 μg/mL). 2,6 diaminopimelic acid (DAP; Merck #33240) was added to support the growth of MGΔ*dapA* at 0.3 mM for overnight cultures and plates, and at 0.15 mM for conjugation and competition assays.

### Mutant construction

All primers used are listed in Table S4.

Inactivation of genes on RP4 plasmid were made using lambda-red recombineering (54): the *cat* gene was amplified from pKD3 with 50bps regions homologous to the region targeted for deletion with Q5® High-Fidelity DNA Polymerase (NEB #M0491). After electroporation into MG1655 cells carrying RP4 and pKD46 (under 0.6 mM arabinose induction), cells were plated with Tc + Chl selection. Individual colonies were checked via colony PCR to test for the presence of both mutant and original plasmids. Colonies showing two amplicons (wild-type gene and resistance marker insertion) were incubated overnight at 37°C in LB medium containing up to 0.03% (w/v) sodium dodecyl sulphate (SDS, Fisher # O267425) to prevent mating aggregate formation (55), and the process was repeated until the wild-type amplicon was lost. The *cat* cassette was excised using pCP20 (54). Mutants were confirmed via Sanger sequencing.

For some experiments, the *bla* gene in pEcoRV was replaced by *cat* (ChlR) or *aph* (KnR), amplified from pKD3 and pKD4 (40) respectively, using primer pairs 025/026 and 027/028 (Table S4). The primers introduced restriction sites, and PCR amplicons were ligated into pEcoRV_AmpR via EcoRI and BsaI digest. pEcoRV variants used in each experiment are indicated in the associated data files. After identifying the EcoO109I RM system in the genome of R1.9, the full system was inactivated using lambda-red recombineering as described above, amplifying the *aph* gene from pKD4 using primer pair 029/030.

### Conjugation assays

Donor and recipient strains were grown overnight from glycerol stock, in LB medium supplemented with appropriate antibiotics. For assays under liquid conditions, 1 mL culture were collected via centrifugation (8000 RCF for 2 min) and resuspended in 1 mL LB with 0.15 mM DAP (washed cultures). 75 μL of each washed donor and recipient were added into fresh 900 μL medium + 0.15 mM DAP in a 24 well plate and incubated for 3 h under constant shaking (150 rpm). For assays on agar, 500 μL each donor and recipient were combined and cells collected via centrifugation. After discarding the supernatant, the cells were resuspended in 100 μL (concentrated treatment) or 1 mL (non-concentrated treatment) LB + 0.15 mM DAP and 15 μL were spotted onto LB agar + 0.15 mM DAP in 24 well plates. Droplets were allowed to dry by leaving the open plates for several minutes in a sterile environment. The plates were incubated for 3 h at 37°C. After incubation cells were carefully resuspended from the agar by pipetting 900 μL of sterile PBS up and down several times. Resuspensions (agar assays) and liquid cultures (liquid assays) were then serially diluted in PBS and appropriate dilutions were plated as 10 μL droplets onto plates selective for donors, recipients and transconjugants (respectively LB agar + 0.3 mM DAP + Ery, LB-agar and LB-agar + plasmid selection, Table S2).

### Competitive lethal zygosis assay

Competitive lethal zygosis assays used the same set up as conjugation assays above but with two competing recipients differing in the expression of fluorescent proteins. The two competing recipients were mixed at a 1:1 ratio, the recipient mix was then combined with the selected donor. Unless otherwise stated, donor and recipient mix were combined at a 1:1 ratio, and the default treatment was the concentrated treatment described above. Recipients and transconjugants were counted respectively by plating 100 μL of appropriate dilutions on LB-agar and LB-agar + plasmid selection, and the proportion of the test strain against the reference strain was calculated as R_test_ / (R_test_ + R_ref_). Initial mixes of recipients were also counted to calculate initial proportions.

### Population dynamics assay

To quantify opportunity cost at longer timescales, donors of R1 or pRK100 plasmids were mixed at a 10:90 ratio with MG1655Δ*lacZ* recipients with various RM systems, and grown in liquid conditions for 24h after 100-fold dilution. Recipient densities were measured in the absence and in the presence of antibiotic selection selecting for conjugative plasmid carriage.

### Whole-genome sequencing, annotation and pangenome analysis

Strains R1.9 and R3.1 were sequenced via MicrobesNG (http://www.microbesng.com). Genomic DNA libraries were prepared using Rapid Barcoding Kit 96 V14 (SQK-RBK114.96) and sequenced on a PromethION 2 Solo (Oxford Nanopore Technologies) using a FLO-PRO114M flowcell. Sequencing reads were basecalled using dorado v2.0.0 with model dna_r10.4.1_e8.2_400bps_sup@v5.2.0 on a NVIDIA A100 with 80 GB memory on the crop diversity high performance computing cluster (56). Sequencing reads were subsampled to 50-fold coverage using Rasusa v0.7.1 (57) before assembly using Flye v2.9.2-b1786 (58) and annotation with bakta v1.11.0 (59) and prokka v1.14.6 (60). A pangenome was constructed using panaroo v1.5.1 with --clean-mode sensitive (61) and genes were classified as shared or isolate-specific according to their presence or absence in each gene family (Table S4).

### Identification of defence systems

Defence systems were predicted from genome assemblies using DefenseFinder v3.0.0 (models v3.1.0) (1) and PADLOC v2.0.0 with PADLOC-DB v2.0.0 (62), with default settings. Predictions were matched between tools where annotations overlapped on the same contig and strand. The analysis was restricted to characterised defence systems by excluding loci detected only by PADLOC with phage defence candidate (PDC), Hma-embedded candidate (HEC), unassigned “other” (e.g. DMS_other) or very short patch repair (VSPR) models. In addition, all predicted proteins were compared with REBASE (63) protein sequences using BLASTP v2.16.0 (E-value ≤ 10⁻⁵). The methyltransferase and restriction endonuclease of the R1.9 Type II system were compared directly with the REBASE entries for M.EcoO109I and R.EcoO109I.

### DNA methylation analysis

Sequencing reads were basecalled with Dorado v2.0.0 using model dna_r10.4.1_e8.2_400bps_sup@v5.2.0 with the modified-base models dna_r10.4.1_e8.2_400bps_sup@v5.2.0_4mC_5mC@v1 and dna_r10.4.1_e8.2_400bps_sup@v5.2.0_6mA@v1, and aligned during basecalling to their cognate assembly. Per-position modification frequencies were computed with modkit v0.6.2 (modkit pileup, default settings). Methylated motifs were identified de novo, without prior specification, from the genome-wide modification calls (6mA, 5mC and 4mC) using modkit motif search (--high-thresh 0.6, --low-thresh 0.2, --min-sites 50). Discovered motifs were then annotated by comparison with a table of known *E. coli* motifs (GATC/6mA, Dam; CCWGG/5mC, Dcm; RGGNCCY/5mC, EcoO109I), which modkit uses only to classify each discovered motif relative to the nearest known motif and which does not restrict the search. Motifs not matching a known motif, including bipartite Type I motifs, were retained and labelled by their sequence. 5mC at the RGGNCCY motif was quantified with modkit pileup restricted to 5mC at the first cytosine of the CC (RGGN^m5^CCY; --modified-bases 5mC --motif RGGNCCY 4), retaining positions covered by at least 10 reads. RGGNCCY sites were counted directly from each assembly. As the motif is palindromic, each site contains one target cytosine on each strand. Methylation distributions (Fig. 4D) were plotted in R v4.5.3 with ggplot2.

Sequence reads with base modification calls were deposited in the SRA as unaligned bam files and are available under BioProject accession PRJNA1538088.

### Genomic context of the defence hotspot

The genomic context of defence-island hotspot 37 (37) in R1.9 and R3.1 was compared using the genes between *nanC* and *lptF* as 10 genes flanking from each side, grouped by Panaroo gene family (Fig. S9). The locus was represented as a graph with gene families as nodes and edges joining families adjacent in either genome, and the two gene orders were aligned on their shared families so that isolate-specific families branch off a common axis. Genes were labelled with their DefenseFinder system and component where coordinates matched exactly.

### Confocal Microscopy and analysis

Microscopy was performed on mixes of 50% unmarked donor with either 25% GFP-marked and 25% RFP-marked recipients for competition assays or 50% GFP-marked recipients for cell death assays. Biofilm morphology was examined immediately following inoculation of 2 µl standard conjugation/competition assay mixes onto 2% LBA coated sterile glass slides. Replicates were subsequently imaged after 3- and 5-hours incubation at 37°C 90% RH. Recipients with stable RFP/GFP expression were paired in reciprocal competitions to control for fluorescent protein associated fitness effects. To assay conjugation related cell death, biofilms comprising donor and GFP expressing recipients were stained in 10µl 20µM propidium iodide (PI) for 15 minutes. PI is taken up by cells with disrupted membrane integrity, making nonviable or dead cells fluoresce red. Images were acquired using a confocal fluorescence microscope (Leica AF6000) set up as follows: objective ×10 plan apochromatic; GFP excitation wavelength 488 nm, emission wavelength 493-715 nm; RFP/PI excitation wavelength 552 nm, emission wavelength 558-779 nm. z-stacks were acquired with Leica LAS X maximum projections (‘FastMaxProjectionFilter’) exported in .TFF format comprising the data for analysis.

Image analysis used a custom Python 3.5 pipeline built on NumPy(64), SciPy(65), scikit-image (66), pandas (67), Matplotlib (68) and seaborn(69). Paired green and red maximum-intensity projections (2048 × 2048 px, 8-bit RGB TIFF) were read, and signal intensity was taken from each colour channel (0–255). For each image, a single mask was built from the summed green and red signal after Gaussian smoothing (σ = 8 px). The mask threshold was set at the start of the histogram valley above the background intensity peak (2-unit bins; first bin within 1.5× of the valley minimum). This retained dim biofilm and excluded only the low-signal area beyond the colony margin. Where background exceeded the usual intensity range, the lowest prominent histogram mode below half the 99th-percentile intensity was used as the background peak instead. The mask was then reduced to the largest connected biofilm region, and any edge-connected background regions covering ≥1% of the field were excluded. To sample every image equally, each biofilm was divided into a fixed number of non-overlapping, background-free polygonal regions of interest (ROIs, n = 20 per image) these are identical in area across the whole dataset. ROI area was set at 0.95 × the smallest biofilm area in the dataset divided by n. ROIs approx. 48,000 µm² were built on an 8 × 8 px grid: seeds were positioned evenly over the colony by k-means clustering with k-means++ initialisation (70,71), and grid cells were then assigned nearest-first to the seeds up to the fixed ROI capacity, with three rounds of seed re-centring. Mean, median and standard deviation of intensity were recorded per ROI and channel, and the red:green fluorescence ratio was calculated as the ratio of ROI mean intensities. ROI values were averaged within each image before treatment groups were summarised as mean ± SEM across pairs of independent images for each treatment x time point.

### Mathematical model of the impact of cost diversity

We model the population dynamics of bacterial strains that can carry up to three defence systems against three corresponding phages, leading to 8 possible genotypes (2^3^ = 8, illustrated in Figure 5A). We consider a system of 8 interconnected communities and track the population density of all 8 possible strains in these communities. Within each community j, each bacterial strain i grows according to a logistic growth model with a base per capita division rate β, a shared carrying capacity within community K, and a fixed per capita death rate δ. Additionally, carriage of any of the three defence systems confers immunity to phages, a strain is therefore protected against a given phage if it carries the corresponding defence system, and remains vulnerable to every phage whose defence it lacks. Mortality from the different phages is additive, and the total phage-imposed mortality for a strain i is described by the term φ_i_ (e.g. φ_1_ + φ_2_ + φ_3_ if strain i has no defence systems). Each defence system is subject to a per-capita fitness cost, c_i,j_, which we model as an additional death rate (similarly to phage-imposed mortality, c_1_ + c_2_ + c_3_ if strain i carries all defence systems). The costs can be community-specific, while the phage-imposed mortality is the same across all communities.

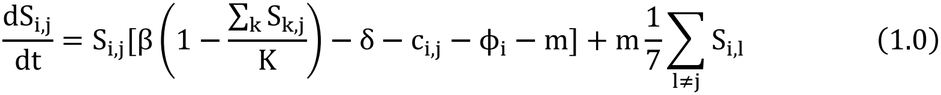

We use our model to explore the effects of defence system cost variation on the diversity of defence systems – number of genotypes at equilibrium (each genotype corresponds to a unique combination of defence systems (present or absent)). To explore a range of cost structures, we varied defence-system costs across a discrete grid of six values (0, 0.08, 0.16, 0.24, 0.32, 0.40). In each configuration, the cost of every defence system in every community was drawn independently and uniformly at random from this grid, and we sampled 10,000 such configurations. Each configuration was simulated from a common initial state with all 8 genotypes present in every community, with each starting abundance drawn independently from a uniform distribution between 1 and 10 (fixed seed). Systems were integrated to time t = 10^5^, after reaching steady state, and a genotype was listed as present if its final abundance in any community exceeded 10^−3^.

**Table 1.** List of parameters and their default values or ranges.

| Parameter | Definition | Dimensions | Default value/range |
|---|---|---|---|
| β | Intrinsic per capita division rate | Time<sup>-1</sup> | 1 |
| K | Carrying capacity of the environment | Dimensionless | 100 |
| δ | Per capita death rate | Time<sup>-1</sup> | 0.1 |
| c<sub>i,j</sub> | Defence system cost | Dimensionless | 0.0 - 0.4 |
| ϕ<sub>i,j</sub> | Phage-related mortality | Time<sup>-1</sup> | 0.2 |
| m | Migration rate between communities | Dimensionless | 0.01 |

To quantify how variable the cost profiles of the three defence systems were across communities, we computed the Euclidean distance of the three costs between every pair of communities (1.1) and averaged these distances over all 28 community pairs (1.2). This mean pairwise distance summarizes the overall distribution of defence costs among communities – it is zero when all communities share an identical cost profile and increases as their cost profiles diverge.

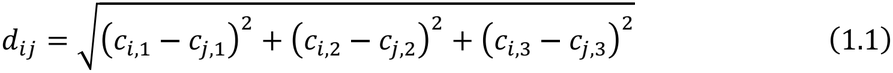

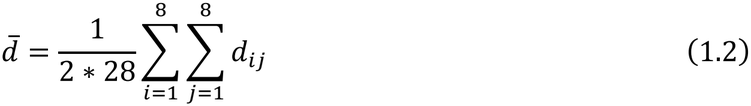

## Notes

### Competing Interest Statement

The authors have declared no competing interest.

### Funding

- Royal Society: URF\R1\231740

