## Supplementary Information for "High and variable costs of immunity against plasmids drive a sparse distribution of defence systems in bacteria"

### Supplementary text

**Relationship between cost heterogeneity and number of genotypes present at equilibrium:** In Fig. 5C, the number of genotypes present at equilibrium increased with the variability of defense costs among communities, with the configurations showing the largest distances between community profiles sustaining the most genotypes. This relationship was positive but noisy, at intermediate levels of variability, a given distance could correspond to a range of genotype counts.This is because the number of genotypes depends on how many communities end up on different sides of the phage-mortality threshold. The phage-mortality threshold is set by the mortality rate a phage imposes on a susceptible genotype, which defines the trade-off: if a defense system costs more than the protection it provides, it is not worth keeping. Costs can differ substantially without crossing the threshold, so at intermediate variabilities, a variability need not mean more genotypes – but at extremes the two align, with the largest variabilities corresponding to the greatest number for coexisting genotypes.

**Binary cost structure:** Supplementary Figure S11 explores the same metacommunity model with a binary formulation of defense costs. Each defense system was assigned one of the two costs, either below (0.15) or above (0.25) the phage-mortality threshold, with all other parameters as in the main text. We evaluated all possible combinations in which all communities share the same costs through to configuration in which they differ maximally. As in the continuous-cost analysis of the main text, the number of genotypes coexisting at equilibrium increased with among-community variability in defense costs. This holds whether variation is measured as the number of distinct community cost profiles (S10A) or as the mean pairwise Euclidean distance between community cost profiles, calculated as in the main text (S10B).

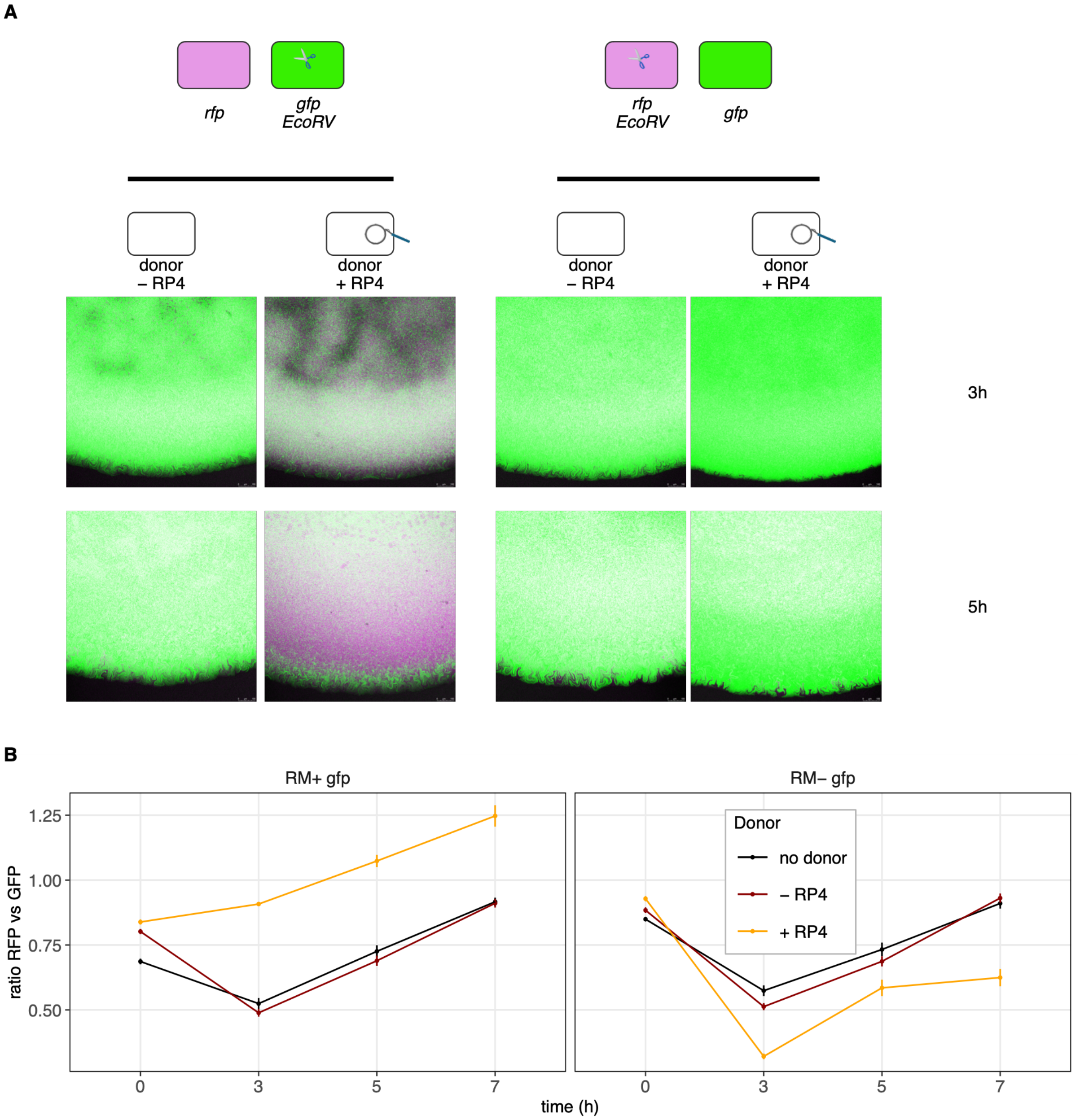


**Figure S1: Outcome of competition between RM- and RM+ strains visualised by confocal microscopy.** EcoRV-carrying and RM-negative strains reciprocally marked with RFP and GFP were competed in the presence of donors with or without RP4 plasmid. The edge of spots was imaged after 3h or 5h at 37C. GFP is shown in green and RFP in magenta. Graphs at the bottom show the ratio of red vs green fluorescence over time, in the absence of donors (black), and with donors without (dark red) or with RP4 (orange). Error bars indicate s.e.m. over 40 regions of interest.

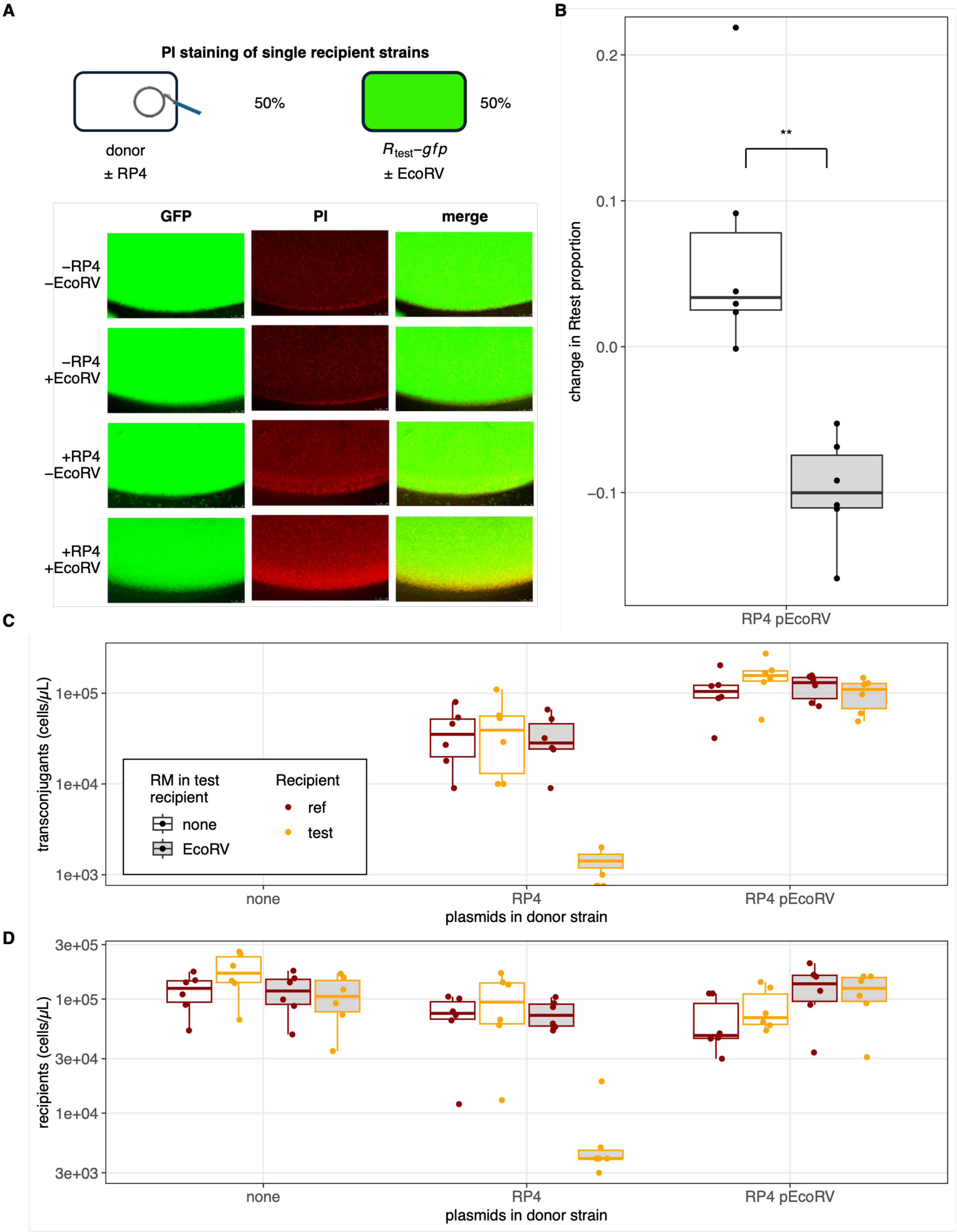


**Figure S2: Details of EcoRV carriage effect in the presence of RP4.** A: shows confocal microscopy images of GFP-marked recipients after PI staining at 3h, and quantification of PI fluorescence intensity over 5h depending on RP4 and EcoRV presence in donors and recipients respectively. PI staining (in red) shows increased fluorescence in RP4 treatments, and is increased specifically when recipients contain EcoRV, corresponding to death of the recipients by lethal zygosis. Death is most apparent at the edge of colonies, where cells are more concentrated (due to the “coffee-stain effect”). Panel B shows the change of proportion of $R_{test}$

recipients against $R_{ref}$ recipients, $R_{test}$ / ($R_{test}$+$R_{ref}$) in the presence of donors carrying both RP4 and pEcoRV. C shows cell density of transconjugants, and D shows total cell density for $R_{ref}$ (dark red) and $R_{test}$ (orange). The centre value of the boxplots shows the median, boxes the first and third quartile, and whiskers represent 1.5 times the interquartile range. Individual replicates are shown as dots (n=6).

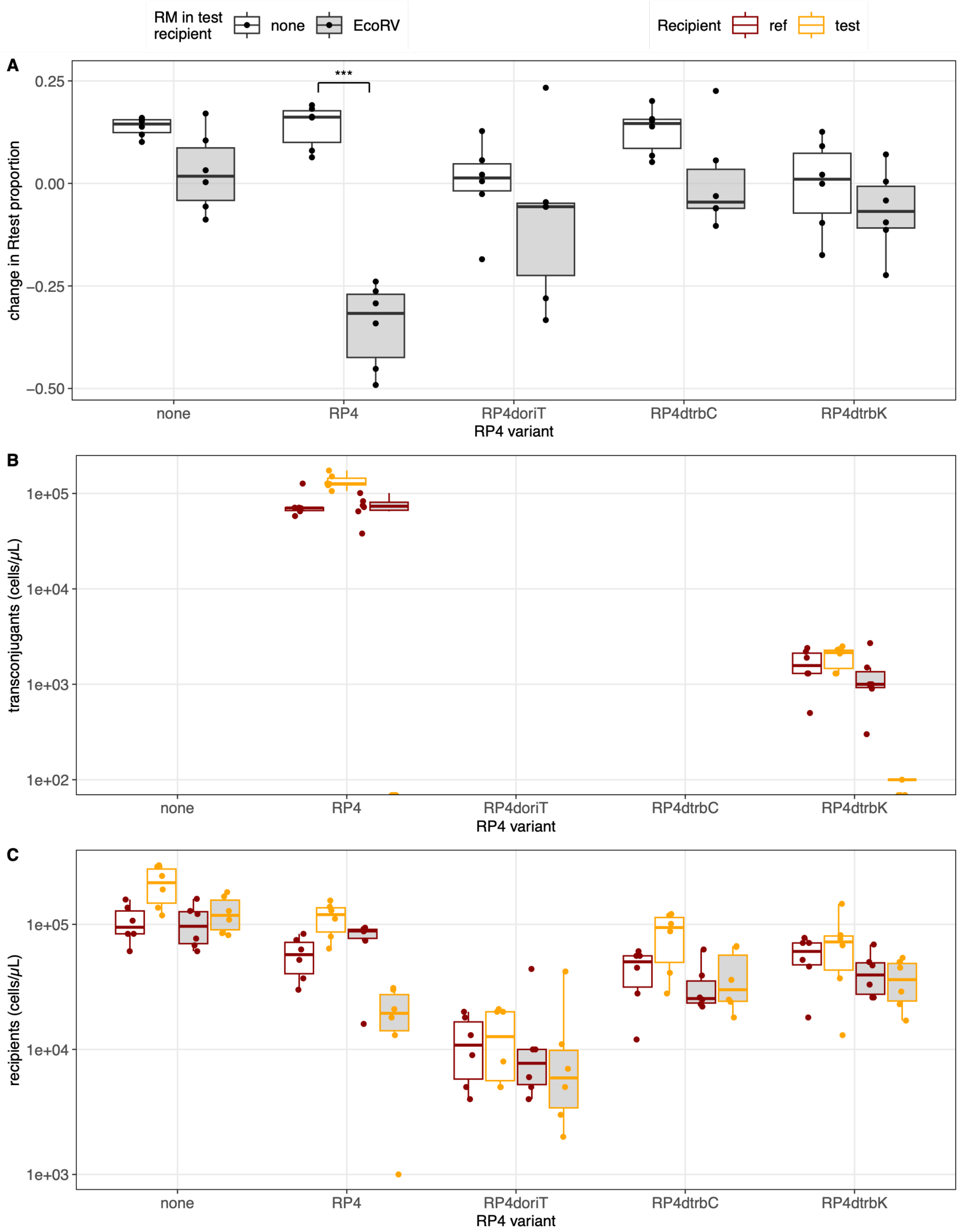

**Figure S3: Effect of RP4 knockout mutants on lethal zygosis.** A shows the change of frequency of $R_{test}$ recipients against $R_{ref}$ recipients after 3h mixing with a donor with either no plasmid or RP4 variants. B shows the cell density of transconjugants, and C shows cell density of both recipient strains for $R_{ref}$ (dark red) and $R_{test}$ (orange). The centre value of the boxplots shows the median, boxes the first and third quartile, and whiskers represent 1.5 times the interquartile range. Individual replicates are shown as dots (n=6).

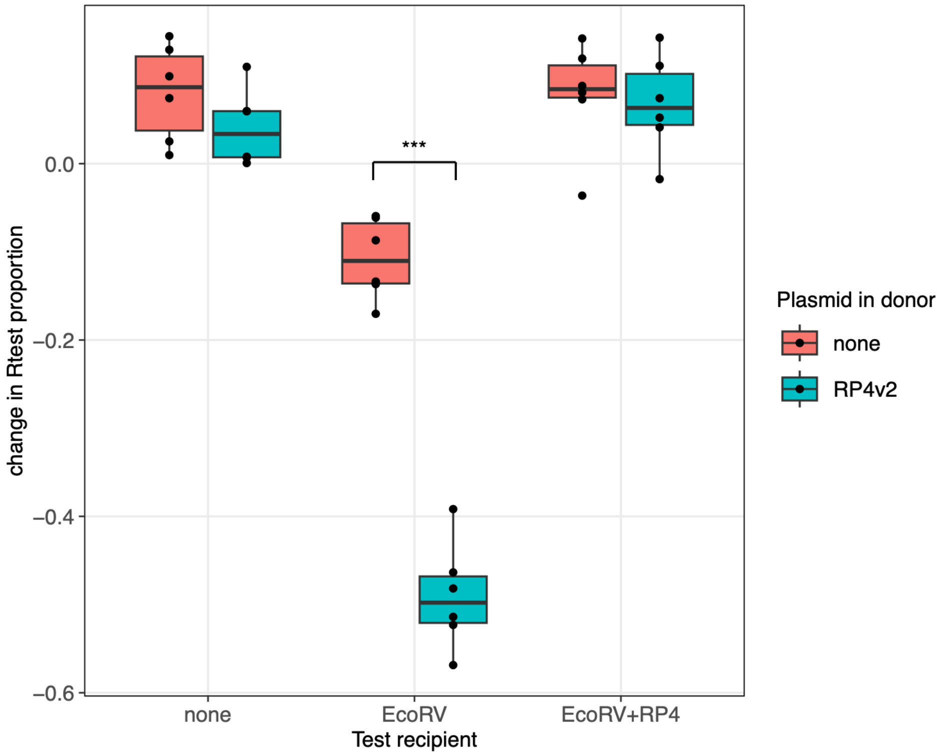


**Figure S4: Effect of RP4 carriage in recipients on lethal zygosis.** The change of frequency of $R_{test}$ recipients against $R_{ref}$ recipients is shown after 3h mixing with a donor with either no plasmid or RP4v2 (a variant of RP4 sensitive to Tc and resistant to Chl). $R_{test}$ recipients carried either no plasmid, pEcoRV, or pEcoRV + RP4. The centre value of the boxplots shows the median, boxes the first and third quartile, and whiskers represent 1.5 times the interquartile range. Individual replicates are shown as dots (n=6). RP4 presence in EcoRV-carrying recipients cancelled the drop in EcoRV-carrying strain proportion associated with RP4 carriage in donors.

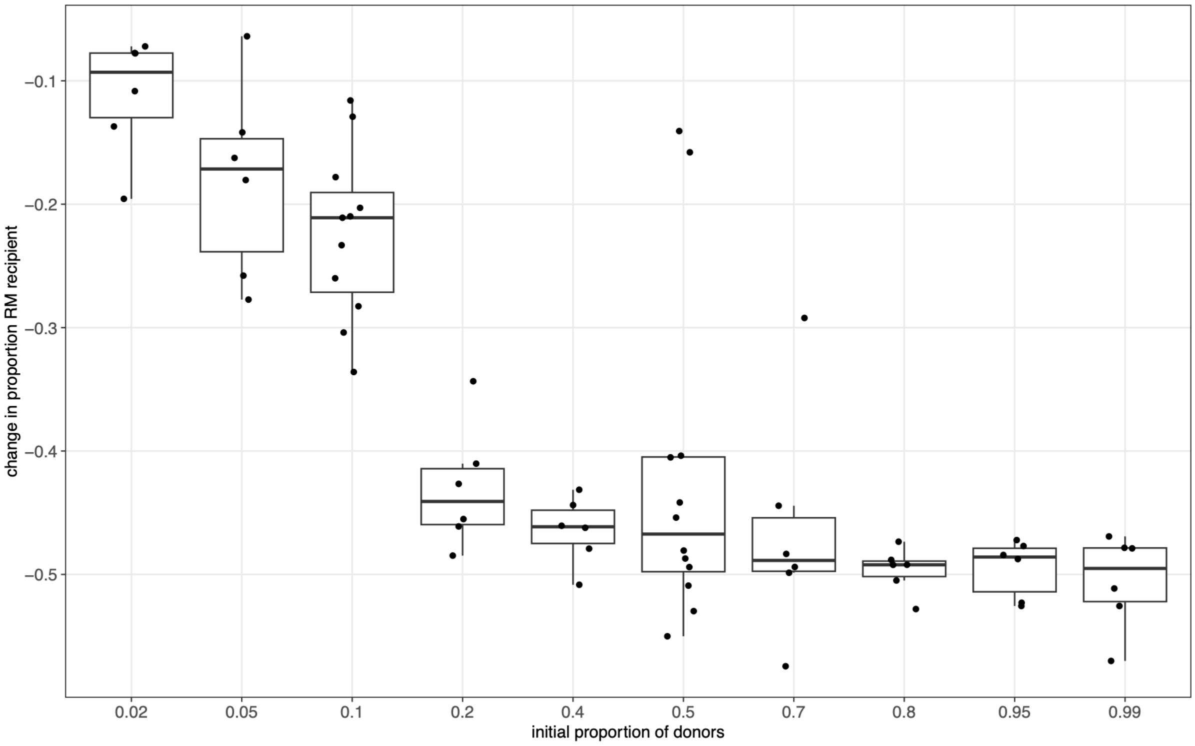


**Fig S5: Lethal zygosis is frequency dependent.** The change in proportion of $R_{test}$ carrying EcoRV against $R_{ref}$ is shown as a function of the initial proportion of RP4 donors. The centre value of the boxplots shows the median, boxes the first and third quartile, and whiskers represent 1.5 times the interquartile range. Individual replicates are shown as dots ($n \geq 6$).

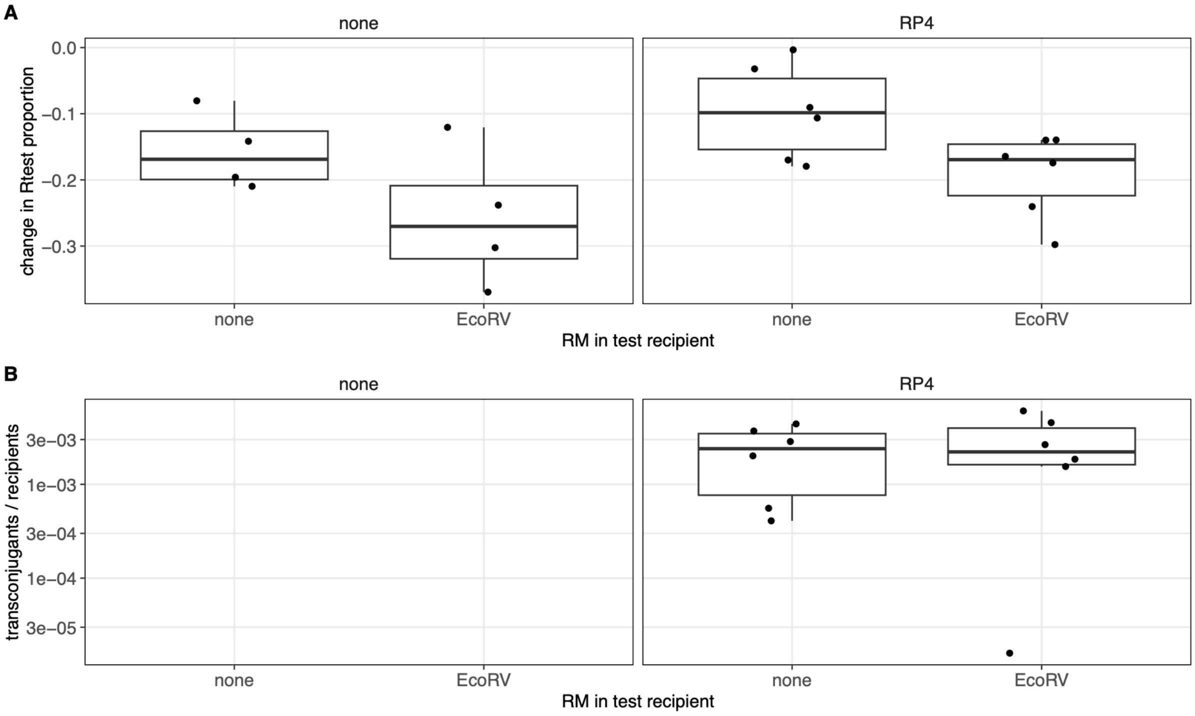


**Figure S6: RP4 plasmid does not cause lethal zygosis in liquid conditions.** A shows the change in proportion of $R_{test}$ (with or without EcoRV) against $R_{ref}$ in the presence of donors with or without RP4. In B, the corresponding ratio of transconjugants to recipients is shown. Total transconjugant and recipient values ($T = T_{ref} + T_{test}$, $R = R_{ref} + R_{test}$) were used here to show that transfer efficiency is strongly reduced compared to agar conditions, as EcoRV recipients showed no transconjugants in this experiment. The centre value of the boxplots shows the median, boxes the first and third quartile, and whiskers represent 1.5 times the interquartile range. Individual replicates are shown as dots ($n \geq 6$). RP4 had no significant effect on $R_{test}$ proportion (change in proportion ~ plasmid * recipient, recipient effect $F_{1,16} = 8.6$, $p = 0.01$, plasmid effect $F_{1,16} = 3.6$, $p = 0.086$).

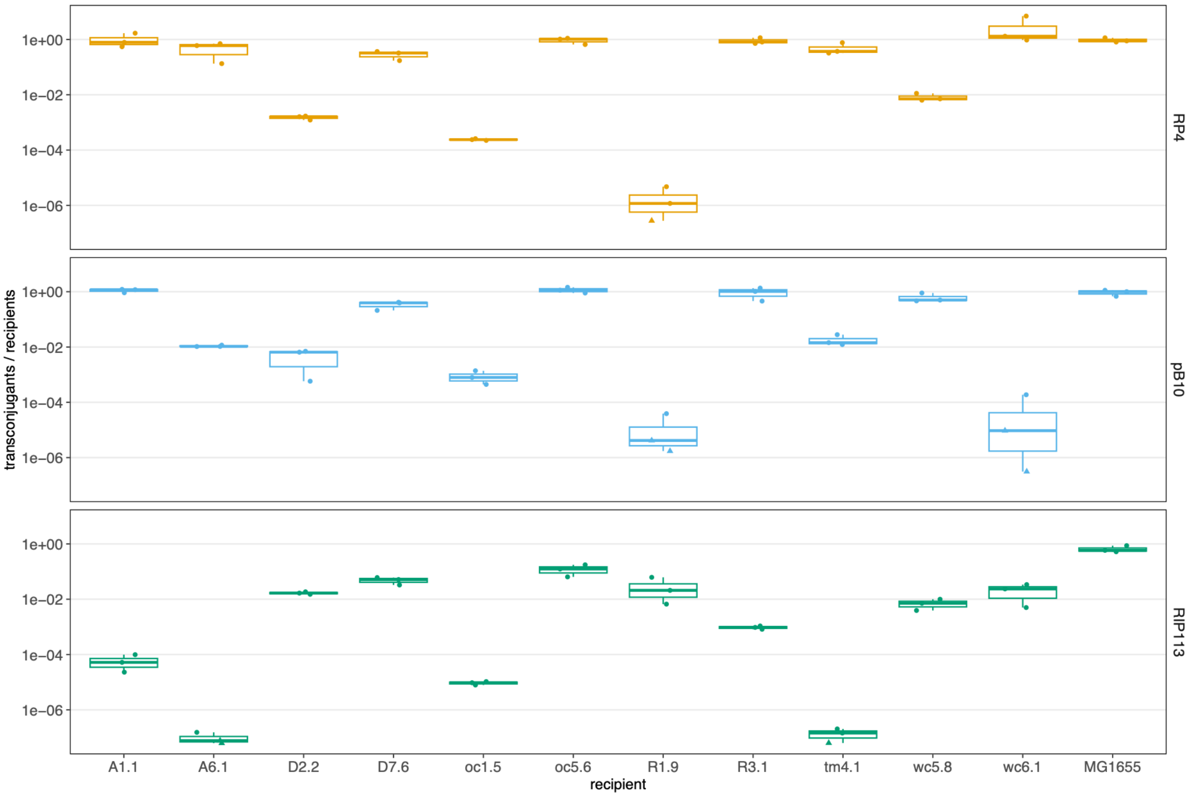


**Figure S7: Conjugation efficiency for 3 plasmids into the natural isolate collection.** Conjugation efficiency was calculated as the transconjugants / recipients ratio. The centre value of the boxplots shows the median, boxes the first and third quartile, and whiskers represent 1.5 times the interquartile range. Individual replicates are shown as dots (n=4).

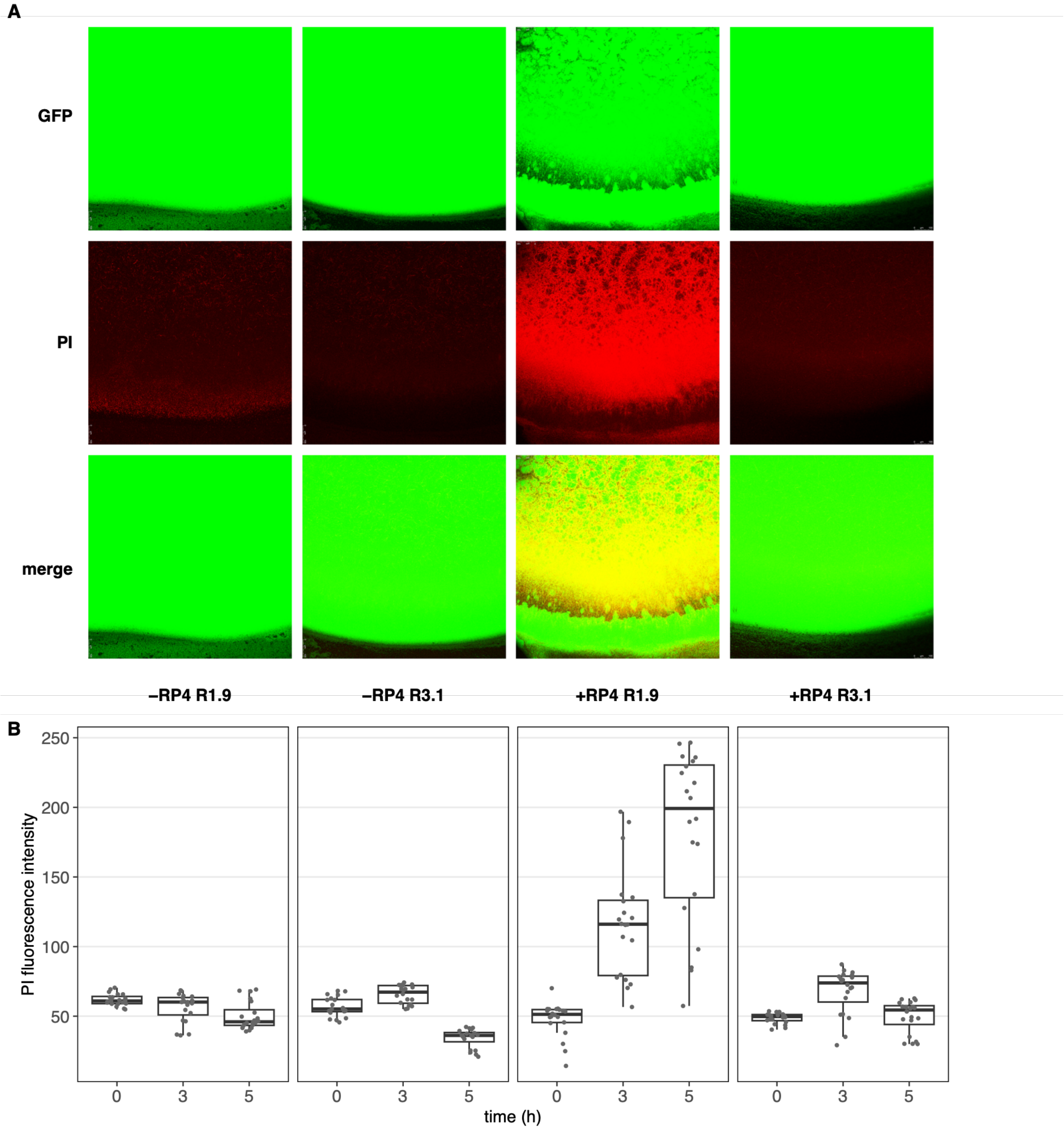


**Figure S8: RP4 effect on cell death in natural isolates.** Confocal microscopy images are shown of GFP-marked recipients (green fluorescence) after propidium iodide (PI) staining (red fluorescence) depending on RP4 presence in donors and recipient identity, at 3h. Graphs show the intensity of PI fluorescence from 0 to 5h.

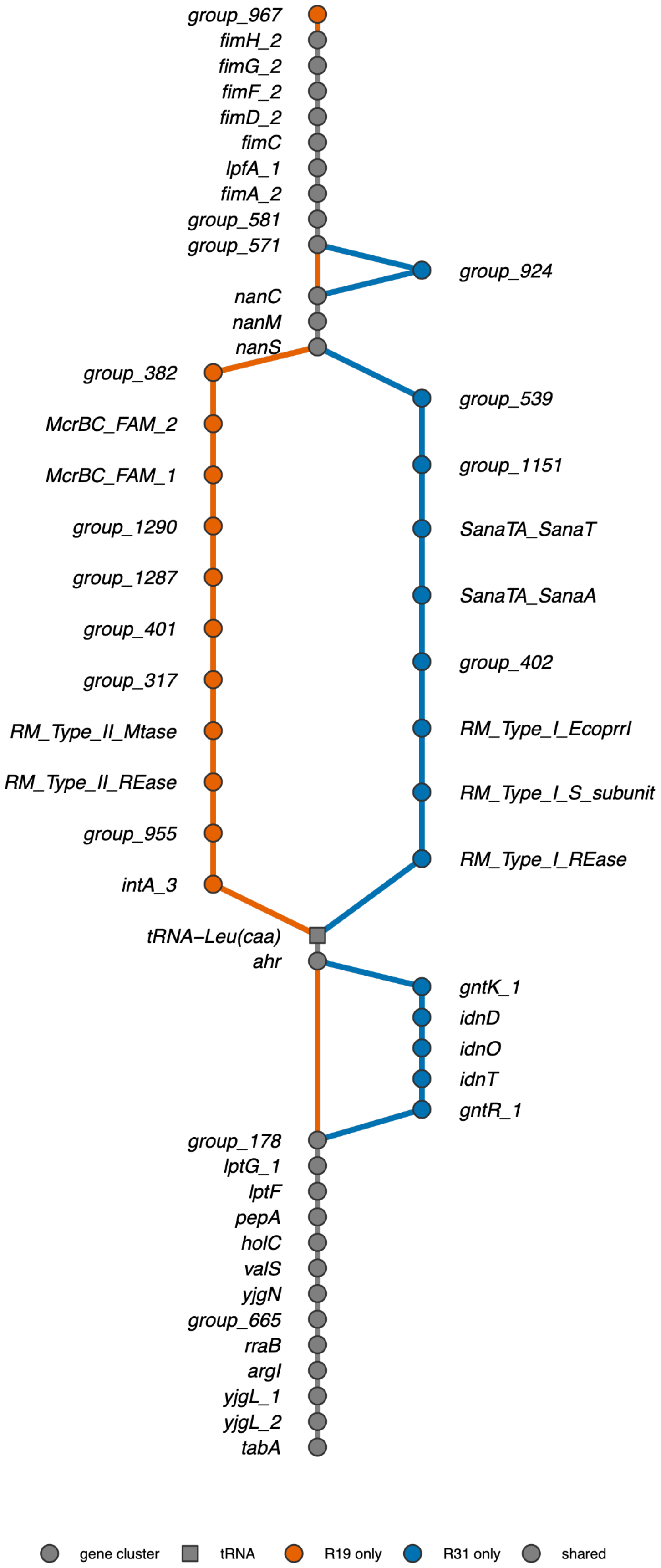

group_967
fimH_2
fimG_2
fimF_2
fimD_2
fimC
lpfA_1
fimA_2
group_581
group_571
group_924
nanC
nanM
nanS
group_382
McrBC_FAM_2
McrBC_FAM_1
group_1290
group_1287
group_401
group_317
RM_Type_II_Mtase
RM_Type_II_REase
group_955
intA_3
group_539
group_1151
SanaTA_SanaT
SanaTA_SanaA
group_402
RM_Type_I_EcoprrI
RM_Type_I_S_subunit
RM_Type_I_REase
tRNA–Leu(caa)
ahr
gntK_1
idnD
idnO
idnT
gntR_1
group_178
lptG_1
lptF
pepA
holC
valS
yjgN
group_665
rraB
argI
yjgL_1
yjgL_2
tabA
gene cluster
tRNA
R19 only
R31 only
shared

**Figure S9: Pangenome neighbourhood of the defence hotspot.** R1.9 and R3.1 are compared. Nodes represent panaroo gene clusters, edges represent adjacency in each genome. Annotations in bold are systems detected in DefenseFinder.

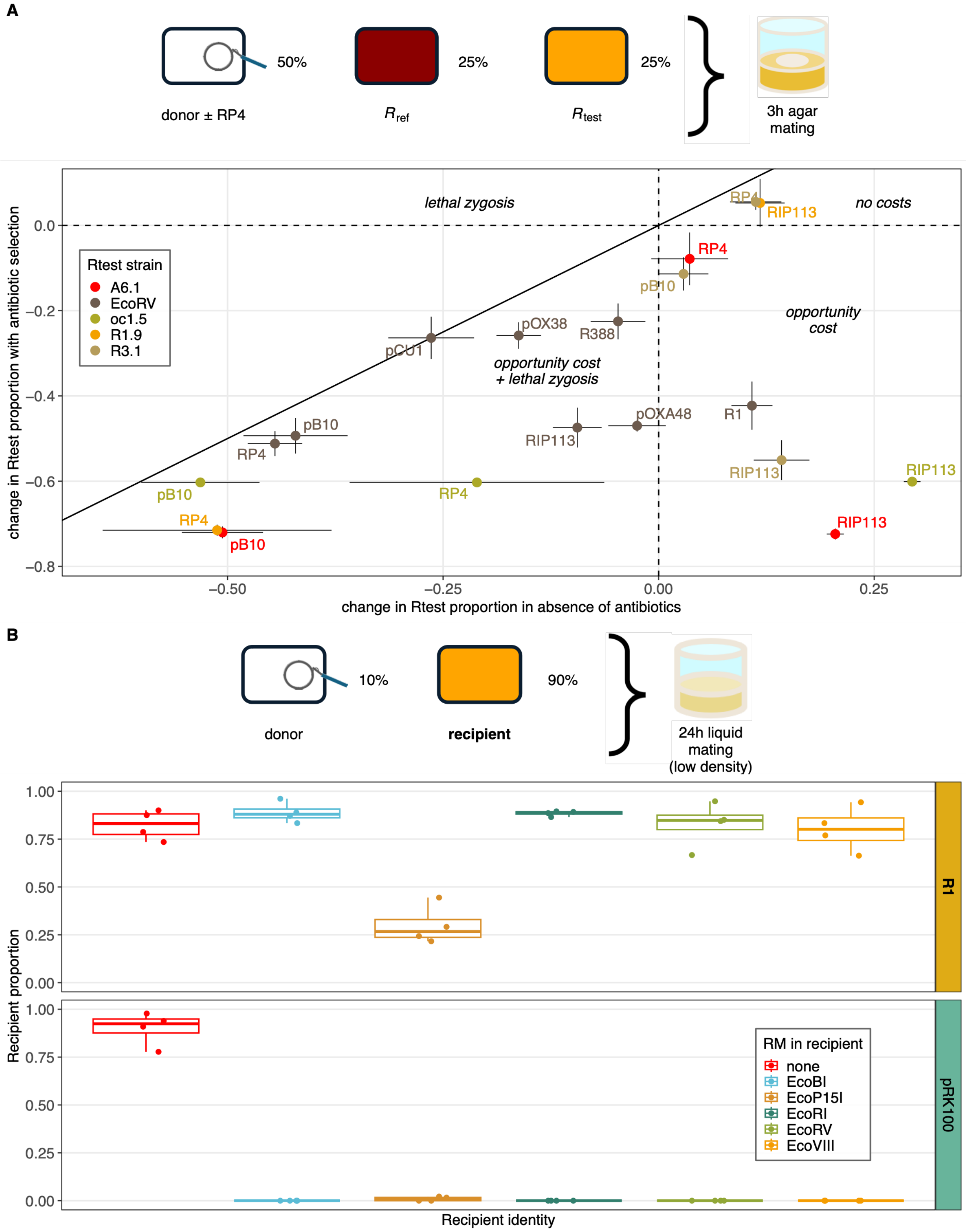

**Figure S10: Comparing lethal zygosis and opportunity costs.** In A, the change in restricting $R_{test}$ proportion is shown from lethal zygosis competitive assays (data from Fig. 2 and Fig. 4), when measured in the absence of antibiotics (lethal zygosis effect, x axis) or in the presence of antibiotics (opportunity cost, y axis), at the end of the assay. Dots show the average across replicates from a plasmid x RM combination, error bars show s.e.m. (n=6). Color shows the identity of the restricting strain and plasmid names are indicated next to the data points. B shows the density of a given restricting strain when measured in the presence of plasmid selection antibiotics after 24h exposure to R1 or pRK100 plasmid. The centre value of the boxplots shows the median, boxes the first and third quartile, and whiskers represent 1.5 times the interquartile range. Individual replicates are shown as dots (n=4).

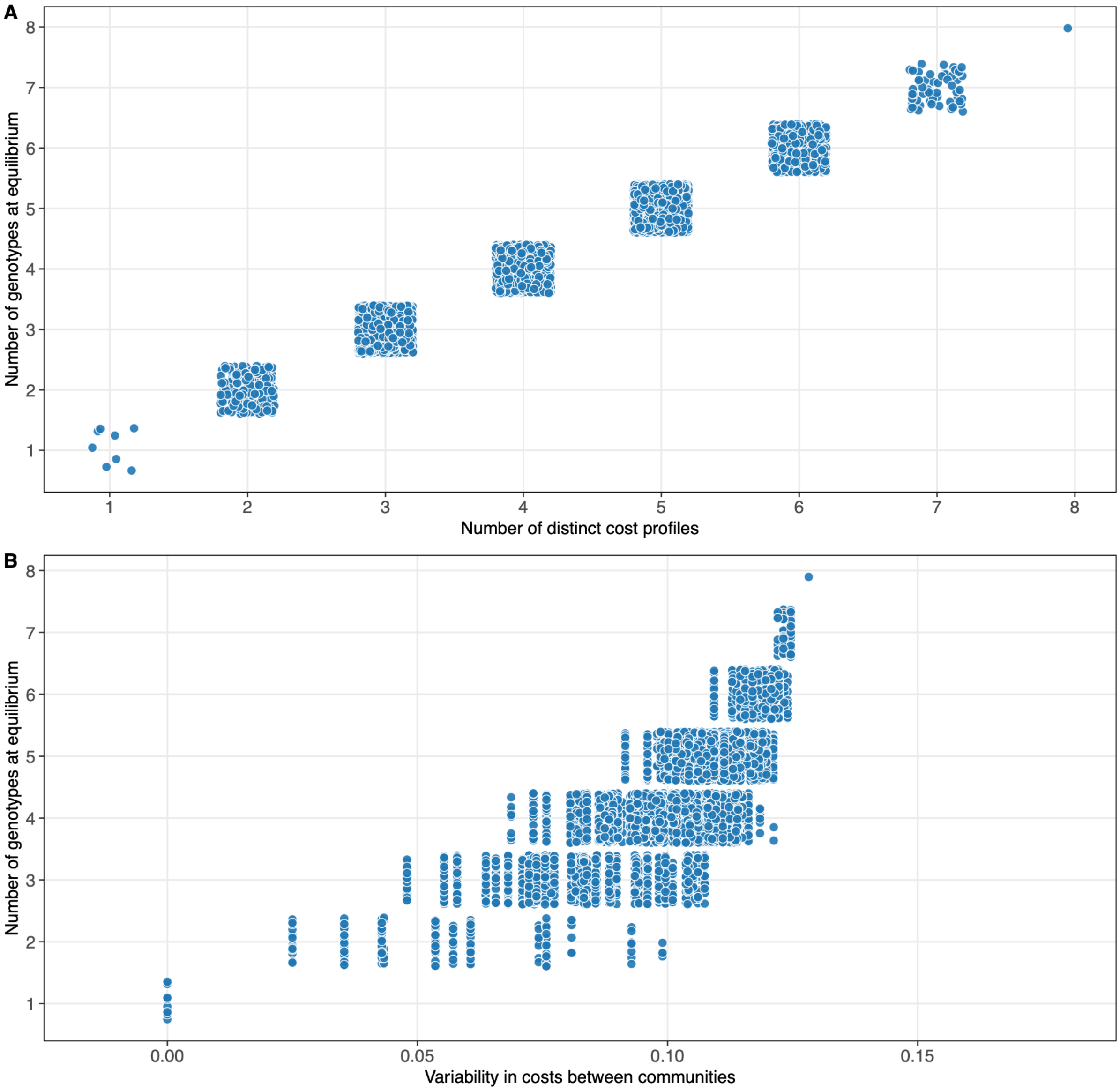

**Figure S11: In the binary-cost model, greater variability of defense costs among communities supports more coexisting genotypes**. Each point is one simulated configuration (n=6435); points are jittered and drawn with white outlines to reduce overplotting. (A) Number of genotypes coexisting at equilibrium as a function of the number of distinct cost profiles present among the eight communities. (B) The same equilibrium genotype counts plotted against the mean pairwise Euclidean distance between the communities' cost profiles. Both the number of distinct cost profiles (A) and the spread of those profiles (B) are positively associated with the number of coexisting genotypes.
